# Robust and rapid approximation of a high-dimensional G via conditional estimation and mixed-effects modeling

**DOI:** 10.64898/2026.11.30.770407

**Authors:** Ned A. Dochtermann

**Affiliations:** Department of Biological Sciences; North Dakota State University

## Abstract

Robust estimation of high-dimensional genetic variance-covariance matrices (**G**) is a notoriously challenging task in quantitative genetics. This estimation typically requires both large sample sizes, specific sampling designs, and significant computational resources. Most current **G** estimation is conducted using Bayesian/Markov Chain Monte Carlo (MCMC) estimation but MCMC estimation quickly becomes intractable with increasing G dimensionality. As an alternative, approaches to reformulating multi-response models as univariate response models can be exploited to allow for rapid and robust estimation of **G** when combined with the use of inbred lines. Specifically, model reformulations wherein individual traits are recoded as factor levels can be fit using mixed-effects models (when dispersion terms can be allowed to vary by factor levels). Resulting correlations between conditional factor means then accurately approximate the sampled **G**. This approach allows for estimation that is currently intractable without significant computational cluster support and, even with such support, pushes the capabilities of MCMC approaches.

## Introduction

The estimation of genetic variance-covariance matrices (**G**) is an essential but challenging aspect of quantitative genetics (*1-4*). The primary challenge is that genetic covariances are difficult to estimate with precision and acceptable certainty (*5, 6*). As a result, drawing appropriate evolutionary inferences, which frequently relies on proper **G** estimation, is often hampered.

Many approaches for estimating **G** have been developed over the more than 100 year history of quantitative genetics, both in terms of experimental methodology and sampling and statistical approaches (*1, 6*). Methodological approaches involve the use of specific breeding designs (e.g. North Carolina I & II Designs, (*1*)) that allow for proper partitioning of non-additive effects to the use of inbred lines. Statistical approaches range from classic ANOVA-based methods reliant on cross-products (*1, 7, 8*) to animal models and Bayesian implementations (e.g. *9, 10*).

While animal model approaches represent the default robust approach, depending on the dimensionality of **G**, these approaches can be both data and computationally hungry depending on patterns of relatedness among individuals included in analyses. An alternative, when possible, is the combination of using inbred lines with restricted estimate maximum-likelihood mixed-effects modeling. Specifically, exploiting the ability to implement multi-response models within univariate frameworks and conditional mean estimation allows for the (relatively) rapid and robust estimation of **G**. Here, I demonstrate the implementation of this method and its performance relative to animal model based approaches and its overall performance at approximating **G**.

## Methods

### The statistical model

The modeled approach is based on reformulating a multivariate model as a univariate model. Consider two variables, *y*_1_and *y*_2_, each of which is measured in the same individuals. We might fit each of these variables in separate models:

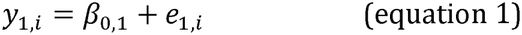

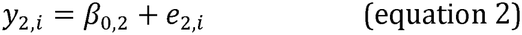

where *β*_0,1_ and *β*_0,2_ are the intercepts for variables 1 and 2 respectively. Given the absence of other predictor variables, here these intercepts correspond to the means of each variable. *e*_i_ is then a random deviation around the variable mean for instance/measurement *i*. The random deviates around these equations will both have means of zeros but can have different variances. In the simplest approach to reformulation, we can rewrite the above two models as:

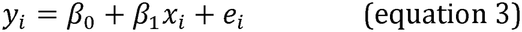

where *x*_*i*_ is a dummy variable that takes the value of 0 for the first variable and 1 for the second variable following standard linear model conventions for categorical variables. In this reformulation the intercept, *β*_0_, is the average for the first variable and *β*_1_ is the *difference* between the averages of the two variables. Put in more standard linear model terminology, *β*_1_ is the contrast coefficient (*11*). *e*_*i*_ is again a random deviation around the variable mean for instance/measurement *i*.

This reformulation then allows multi-response data to be fit with a univariate model. This approach has been used for multi-response models in, at least, initial implementations of the `MCMCglmm` package in `R` (*12*) and was an earlier approach to using `proc MIXED` in `SAS` to fit repeated measures multi-response models (*13*). However, this approach should only be implemented when the random deviates (i.e. residuals) can be fit to have different variances for each variable, as is possible—for example—using the `glmmTMB` package in R (*14*).

Relevant to our purposes here, we can also calculate correlations between the fixed effects for a conditional model, i.e. the correlation between estimate coefficients over repeated sampling (*15*). With our reformulated model, this is then the estimated correlation between variable means. Depending on assumptions and our sampling design, e.g. when analyzing individuals from inbred lines, this will be our genetic correlation.

### The breeding design

The above statistical approach can be combined with data from inbred lines to allow for rapid and robust estimation of **G**. Inbred lines have a long history of use in evolutionary biology because they allow for the (putative) disentangling of genetic and environmental contributions to phenotypic variation (*4*). For example, by repeated mating of full siblings (Figure 1A), the inbreeding coefficient rapidly increases (Figure 1B) with a concomitant decrease in genetic variation (*4*). This type of breeding design allows researchers to quickly (~20 generations of breeding) to create populations, i.e. lines, within which individuals are, effectively, genetically identical and homozygous at all alleles. With the breeding of multiple lines, e.g. by starting from different families or different sets of siblings, differences between individuals within lines can be attributed to environmental effects while average differences between lines can be attributed to genetic differences. This breeding design represents the workhorse of genetics and underpins the utility of model systems like *Drosophila spp*. and many rodent models.

**Figure 1.**
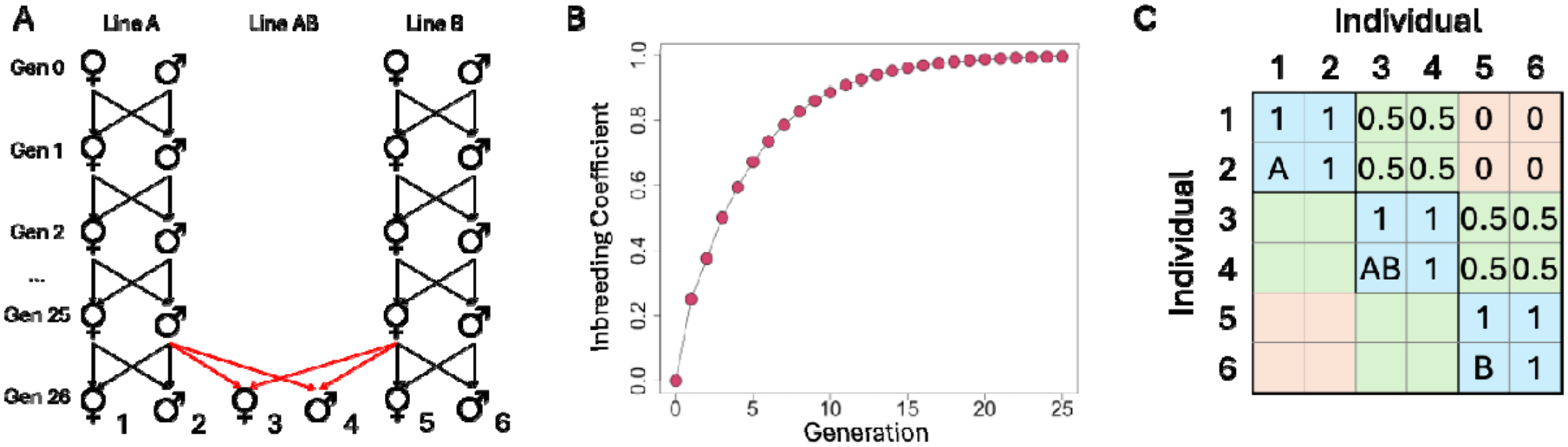
Inbreeding design and resulting inbreeding coefficient and relatedness for line crosses. (A) In a full-sib breeding design, in generation 1 (Gen 1), a daughter and son of unrelated parents (Gen 0) are mated to each other. This is repeated in subsequent generations (Gen 2 … Gen X) with full siblings mated singly to each other (following Falconer & Mackay 1989). Once sufficient inbreeding has occurred, an individual from one line can be bred to an individual of another line and the resulting offspring (here in Gen 26) will be, roughly, genetically identical within line, albeit only for that one generation. (B) In this breeding design, the inbreeding coefficient rapidly approaches 1 (indicating homozygosity and probability of alleles being common by descent). The inbreeding coefficient increases as: . (C) The resulting pedigree for 2 individuals from each of two lines and one cross after 25 generations, with crossing of lines A and B for a 26^*th*^ generation. Within lines, relatedness will be ~1, between lines ~0, and between the cross and parental lines ~0.5. Blue boxes include the relatedness between the two individuals for the line and the line or cross ID. Green boxes are the relatednesses between individuals of crosses and parental lines. Orange boxes are the relatednesses between lines, assuming unrelated parents in Gen 0. Relatedness matrices are symmetrical and lower triangle elements are not shown here.

Inbred lines can be combined with the above statistical approach to simplify estimation of **G**. Specifically, equation 3’s reformulation can be implemented as a mixed-effects model with inbred line included as a random effect:

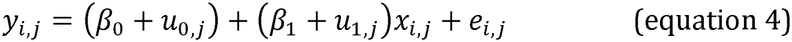

where *u*_*j*_ is the deviation of line j from the overall means for each variable. The first parenthetical therefore gives the average for variable 1 (the intercept) for line j and the second parenthetical gives the differences in averages between variable 1 and variable 2 for line j. When fit as a conditional random effects linear model, standard and fast statistical routines (e.g. `glmmTMB` in `R`, (*14*)) then calculate the correlations between fixed effects. In equation 4’s implementation, these correlations are then the correlation between *β*’s after accounting for the among- and within-line genetic variation. Since in the reformulated model the *β*’s correspond to variables/traits, the correlations are then the off-diagonal elements of **G**.

Importantly, equation 4 can be expanded to more than two variables by simply continuing the reformulation approach and adding additional *β* contrast coefficients and x dummy variables. The x variables then take the value of 1 for a specific variable and 0 for all other variables (i.e. for *h* traits, there will be *h* – 1 *x*’s and contrast coefficients).

### Comparison of approaches

To demonstrate the effectiveness of this approach, I compared **G** estimation based on conditional fixed effect correlations and Markov-chain Monte Carlo (MCMC) estimation-based animal model implementation. For this comparison, I constructed random samples of individuals from *k* inbred lines with known underlying genetic correlations between 2, 5, 10, and 25 traits. **G** was estimated with equation 4 fit using the `glmmTMB` package in the `R` statistical program (*14*). **G** was also estimated using the `MCMCglmm` package (*8*) using simple priors (see below) and a minimal number of iterations. Importantly, the chain length used here for `MCMCglmm` is far below that which would be the acceptable for estimation with empirical data, which biases any computational comparison heavily in favor of the MCMC approach at the outset (nonetheless, the MCMC approach is much, much slower). Estimation of **G** from each method was compared to its known value(s) and the computational time of simulations compared between methods. Simulations were conducted on Mac Mini with an M6 processor, 24GB of RAM, and a 512 GB SSD.

Estimates of **G** from each modeling approach were then compared to the known sample parameters based on the percent error of dimensional compression, calculated as the ratio of the second to first eigen value of each matrix. Dimensional compression was used as a metric as it has previously been identified as a parameter of interest regarding the effect of different evolutionary processes on **G** (*16*). Percent error was calculated as: 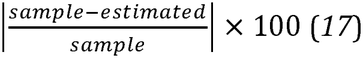. Lin’s concordance correlation coefficient (CCC) was also calculated for the correlations of the sample versus estimated correlations (*18*). Lin’s concordance correlation coefficient measures the association between values like a standard correlation coefficient but forced to a 1:1 relationship, making it superior for evaluation of estimation robustness (*18*). Values of 1 would indicate equality of values whereas a Pearson’s correlation of 1 would only indicate proportional equality. Comparisons were to the sample’s parameters only, as opposed to the generating population, so that estimation error alone rather than estimation error + sampling error was assessed.

### Simulation coding

Coding for the creation of datasets is available using the `high_dim_df` function (available at the repository linked to under *Data availability*). This function generates phenotypes for individuals from 21 inbred lines for *h* traits. Inbred lines were generated based on crosses of 6 starting lines and then all-possible pair-wise combinations of lines (21 total lines). This mimics conventional use of inbred lines where initial crossings result in genetically identical individuals within crosses. `high_dim_df` function produces phenotypes based on the pattern of line crossing (`Cross`) and produces a corresponding relatedness matrix for use with animal model fitting. Relatedness within lines is set to 0.999, between unrelated lines relatedness is set to 0, and relatedness between crossed lines is set to 0.4995. `MCMCglmm` does not allow off-diagonal relatedness to be set to 1, forcing these reduced values. The generation of pedigrees associated with inbred line crossing also reveals why the use of inbred lines is efficient: this crossing results in dense concentrations of relatednesses of ~1 and ~0.5 (Figure 1C).

Simulated data were fit to the reformulated model using `glmmTMB` as:

~~~
mod_TMB <-glmmTMB(value~variable-1+(variable|Cross), dispformula = ~variable,data=coerced.data)
~~~

Simulated data were fit to an animal model using `MCMCglmm` as:

~~~
multi_prior<-list(G=list(G1=list(V=diag(k),nu=k+1)),
                         R=list(V=diag(k),nu=k+1))
mod1_mcmc<-MCMCglmm(fixed=MCMCglmm_formula,
random=~us(trait):Cross,rcov=~us(trait):units,
nitt=1300,thin=1,burnin=300,
family=rep(“gaussian”,k),prior=multi_prior,verbose=F,data=df$df)
~~~

Fifty simulated data sets with k = 3 were generated for sample sizes of 25 per line and were fit to `glmmTMB` and then the `MCMCglmm` models and the execution time of each recorded. Mean metrics and their standard errors were then compared between fitting methods. Only 100 data sets were fit for this comparison due to the computational time necessary for MCMC fitting (see below).

Finally, to examine the performance of model reformulation-based estimation for high-dimensional **G** estimation, I also examined the performance of the approach to estimate 3, 5, 10, and 25 trait **G**s with sample sizes of 50 and 100 individuals per line. 100 simulations of each sample size and **G** combination were conducted. These models were fit as above but expanded to the additional traits. Computational time and estimation metrics were evaluated for the interactions between G matrix size and sample size.

### Data availability

All simulation, analysis, and plotting code is available at 10.5281/zenodo.24664982.

## Results

### REML-based reformulation versus MCMC

Estimation of **G** was consistent with the actual values of the sample and generally unbiased (Figure 2A & 2B). REML-based reformulation well captured sample values based on both percent error and CCC. In contrast, pedigree-based animal model estimation poorly, largely due to the short chain length necessary for simulation here (Figure 2A & 2B). Further, there was a major difference between the two approaches in terms of computational performance. Despite MCMC chain length being insufficient for empirical estimation, and producing far poorer estimatesx, MCMC fitting required ~100-times the computational time (Figure 2C), demonstrating the challenge of using these methods. This difference rapidly increases with increasing dimensionality of **G** as well.

**Figure 2.**
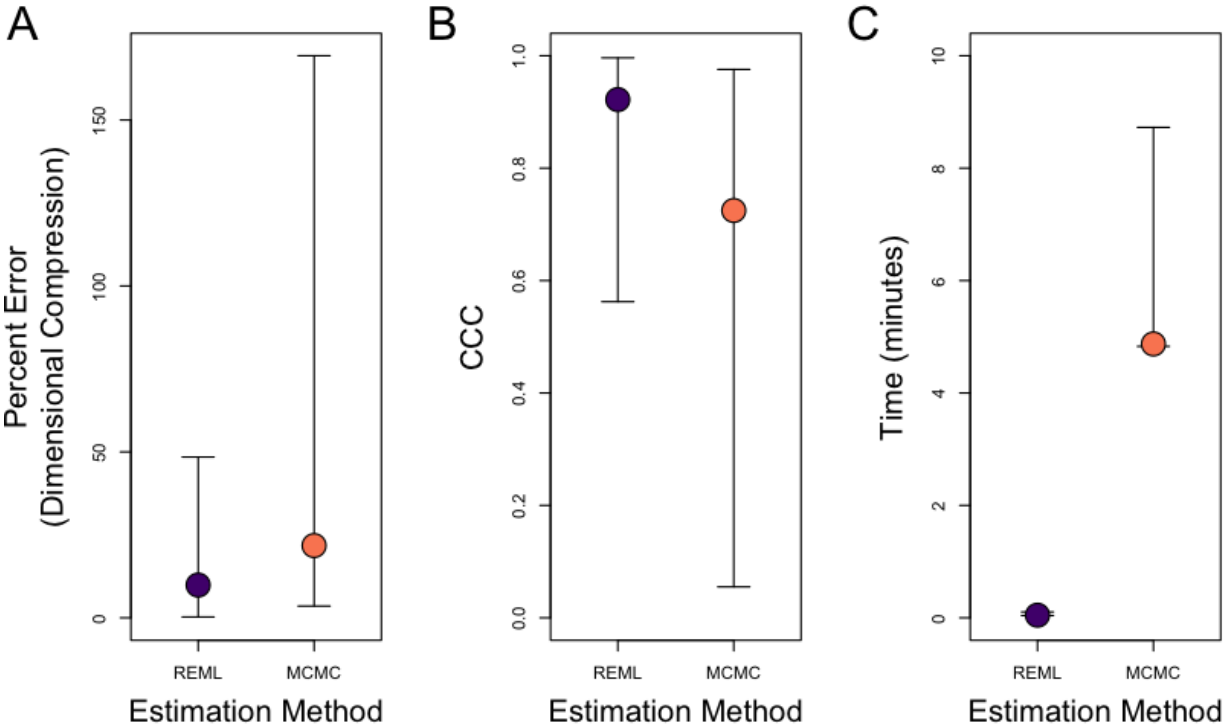
Performance of reformulated, REML-based estimation versus MCMC-based estimation for the calculation of three-trait **G** matrices. (A) Percent error of dimensional compression was low for both estimation methods and, concordantly, Lin’s concordance correlation coefficient was high (B). (C) Computational time was dramatically higher for MCMC-based estimation—despite the fact that chain lengths were shorter than would be acceptable for publishable, empirical estimation. REML estimation took <1 second whereas MCMC estimation took ~10 minutes per simulation.

### REML-based performance

REML-based estimation of genetic correlations was, surprisingly, both accurate and precise across the range of **G** sizes (Figure 3A). Even the smallest sample sizes (50 individuals per line, 1050 individuals total) allowed reasonable estimation of the largest **G**s, despite this requiring the estimation of 300 unique correlations (Figure 3B). Unsurprisingly, even with REML-based reformulation, estimation of a 25 dimension G matrix took an appreciable amount of time (Figure 3C).

**Figure 3.**
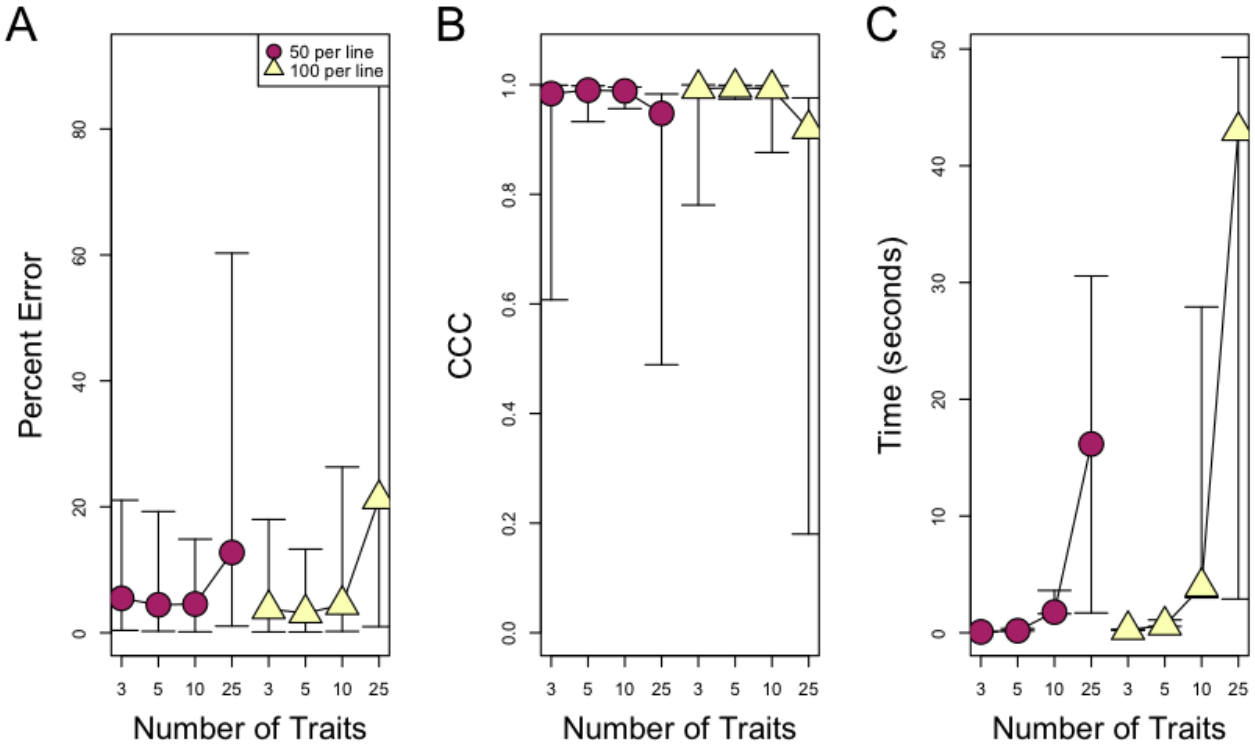
Performance of reformulated models for estimation of **G** using `glmmTMB` in `R`. (A) Percent error of dimensional compression was low but went up dramatically with the increase of dimensionality from 10 to 25. This is not surprising as the estimation of a 10-trait **G** requires estimating only 45 unique correlations but a 25-trait **G** jumps to *300* unique correlations. Consequently, this represents impressive accuracy given the expansion in estimation requirements. (B) Lin’s concordance correlation coefficient remained high across the number of traits. (C) Again, the jump from 45 to 600 correlations being estimated resulted in a substantial increase in computational time for the largest number of traits but, even at these matrix sizes, model runs only took around 30 seconds, 1/20^*th*^ the time pedigree-based approaches took for fitting a 3-trait matrix and ¼ the sample size. Notably, doubling the sample size more than doubled computational time for reformulated models.

## Discussion

Reliable estimation of **G** has long been a challenge for empiricists, requiring frequently infeasible sample sizes. This has hindered the testing of evolutionary theory or limited tests to small components of **G**, raising questions as to how well our theory matches empirical results (*16*). The use of inbred lines has long been argued as a way by which this limitation can be eased but statistical estimation of **G** has remained a challenge. Here, I have demonstrated that reformulation and examination of conditional models provides a rapid and robust route to G estimation.

There are, of course, caveats to this approach. Of these, two in particular require specific discussion. First, the use of inbred lines—whether in this or other implementations— requires the assumption that among-line differences are genetic while within-line differences are environmental. This is unlikely to be wholly true, as evidenced by recent demonstrations of the ecological and evolutionary importance of intra-genotypic variation (*19-24*). However, the assumption may hold on average (*25*). Potential environmental contributors can also be incorporated into equation 4 as additional covariates. In doing so, care should be taken that sensible centering is conducted (*26*) and, at a minimum, covariates should be mean centered. It is worth noting, though, that similar assumptions about genetic versus environmental contributions are made with other modeling approaches. For example, even with pedigree-based estimation approaches, environmentally-determined similarity among relatives is assumed to be either modeled (via covariates or multiple-matrix approaches) or will be conflated with additive genetic (co)variance (*10, 27*).

Second, this reformulation approach is restricted to estimates of standardized **G**. This approach robustly estimates genetic *correlations*. Genetic variances are *not* reliably estimated (Supplementary Figure 1). For many questions, this restriction will not be acceptable and **G** estimation will instead need to be conducted using formal animal model approaches.

Despite these caveats, a REML-based reformulation modeling approach allowed robust estimation of high-dimensional **G** matrices. While computational advances and computing-clusters have made **G** estimation via MCMC more tractable, estimating the full **G** for 15+ traits remains challenging and expanding dimensionality further can require complicated parallelization and purpose-built use of GPU clusters (Nakagawa, personal communication). Consequently, the reformulation approach described here when combined with the use of inbred lines allows for empirical estimation of **G** not possible with other approaches. For questions requiring high-accuracy, high-dimensional **G** estimates— for example in evaluating alternative fitness landscape topographies (*16*)—this approach represents an essential tool for empiricists.

## Data Availability

All code for the above simulations and plotting of Figures 2, 3, and S1 is available at: https://zenodo.org/records/24664982

## Acknowledgements

NAD was supported by NSF-2222929.

---

**Supplementary Figure 1.**
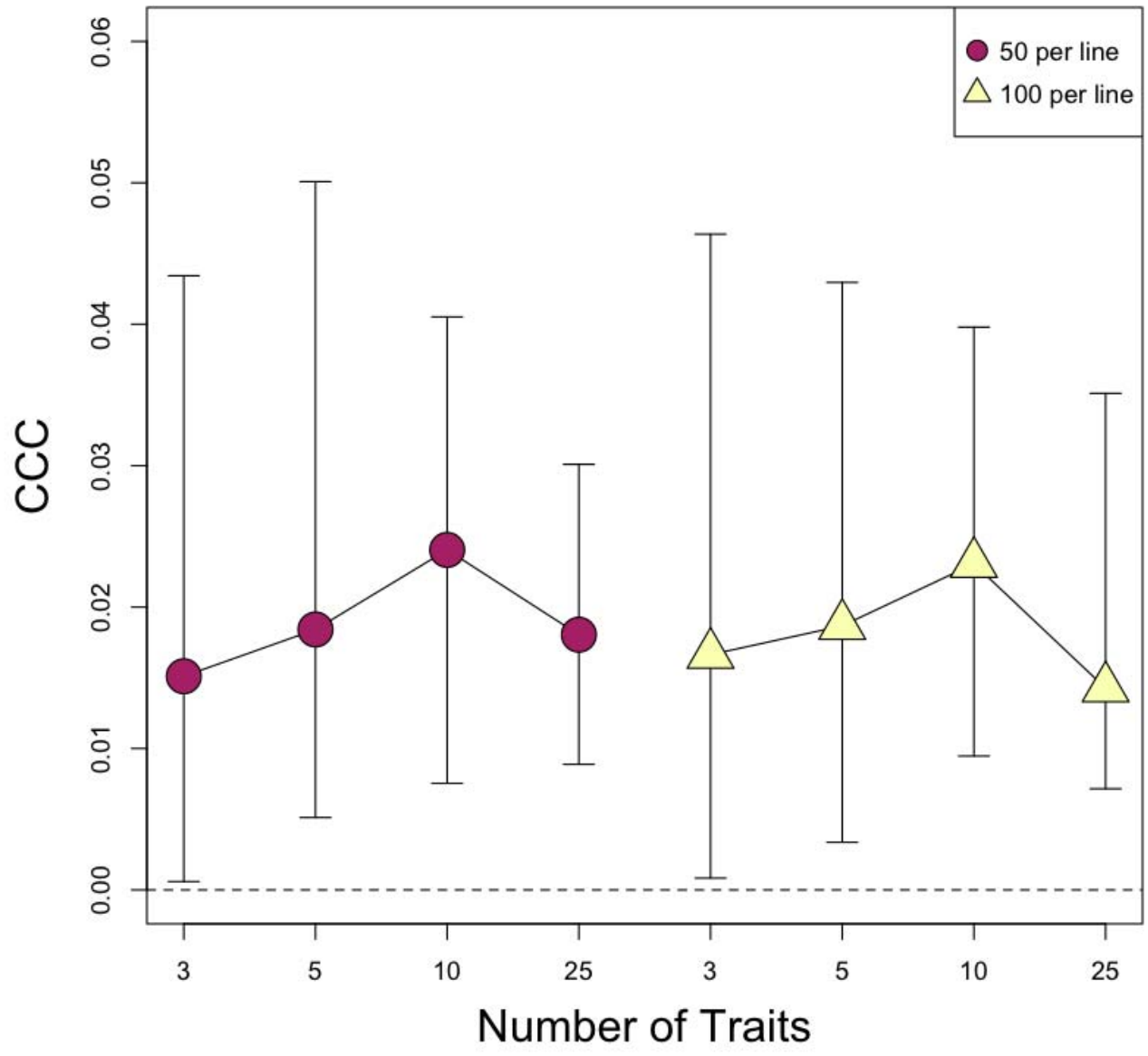
Lin’s concordance correlation coefficient for the marginal variances. Regardless of sample size or matrix size they are, as expected, approaching zero (note axis). This is due to why and how they are being estimated and expected but important to note as a major limitation of this statistical approach.

## Notes

https://zenodo.org/records/24664982

### Competing Interest Statement

The authors have declared no competing interest.

